# Evaluating Ligand- and Structure-Aware Graph Neural Networks for MCL-1 Affinity Prediction: Internal and External Benchmarking

**DOI:** 10.64898/2026.12.02.770741

**Authors:** Shally Sultana Choudhury, Elamathi Natarajan

## Abstract

Myeloid Cell Leukemia-1 (MCL-1) is a well-validated anti-apoptotic drug target. However, it is challenging to reliably assess the affinities of structurally diverse compounds for MCL-1. Four graph neural networks based on the common GINE encoder were investigated: ligand, ligand+protein, cross-attention and interaction-aware. Models were trained and tested using 1,617 manually selected ChEMBL *Ki* values for MCL-1, alongside five human MCL-1 crystal structures (5FDR, 3MK8, 6QYO, 5LOF and 4HW2; 2.10-2.80Å). Ligand conformations were derived through maximum common substructure (MCS) superimposition onto each structure’s canonical ligand. Scaffold cross-validation was performed five times. Of the five crystal structures, the ligand-only model produced the best average in-scaffold RMSE (0.588–0.629 *pKi*; Pearson r = 0.92–0.93) and the ligand+protein and cross-attention models showed slightly improved results for 5FDR. However, incorporation of protein information did not improve results. Neither was application of the Huber loss universally beneficial. Furthermore, the pose-aware network was invariably poorer (RMSE = 0.660 - 0.715). Y-scrambling produced similar RMSE values to the standard deviation of the labels (1.641–1.647 compared to 1.63; R² = −0.032 to −0.006), suggesting that results were not due to random variation. Of an external test set of 1,247 BindingDB molecules, which were not present in the training data, 68.6% showed Tanimoto similarity ≤0.3 to training molecules. Model error rose with decreasing similarity. Overall, the interaction-aware model outperformed the ligand-only model (RMSE 1.019-1.218 vs 1.211-1.347). Benefits were most marked for low similarity molecules. For all five structures, the interaction-aware model gave the best RMSE. Bootstrapping confirmed that the difference in results was not zero for four structures. Nevertheless, seed-wise analysis (n=5) was not statistically significant (Wilcoxon p=0.125-0.8125) and hence is exploratory. Given that each compound is associated with one fixed crystal structure, it is still ambiguous as to whether any improvement is due to enhanced understanding of inter-molecular interactions or additional model complexity. Internal scaffold stratification results were encouraging for new chemotypes and thus similarity-based applicability domain analysis should be undertaken. Overall, these models are more appropriate for prioritisation rather than quantitation of MCL-1 compounds.

**Graphical abstract:** Figure 1.
Graphical abstract illustrating the key findings of this study
(Graphical abstract generated using Grok AI. The authors take full responsibility for the content and accuracy of the image).

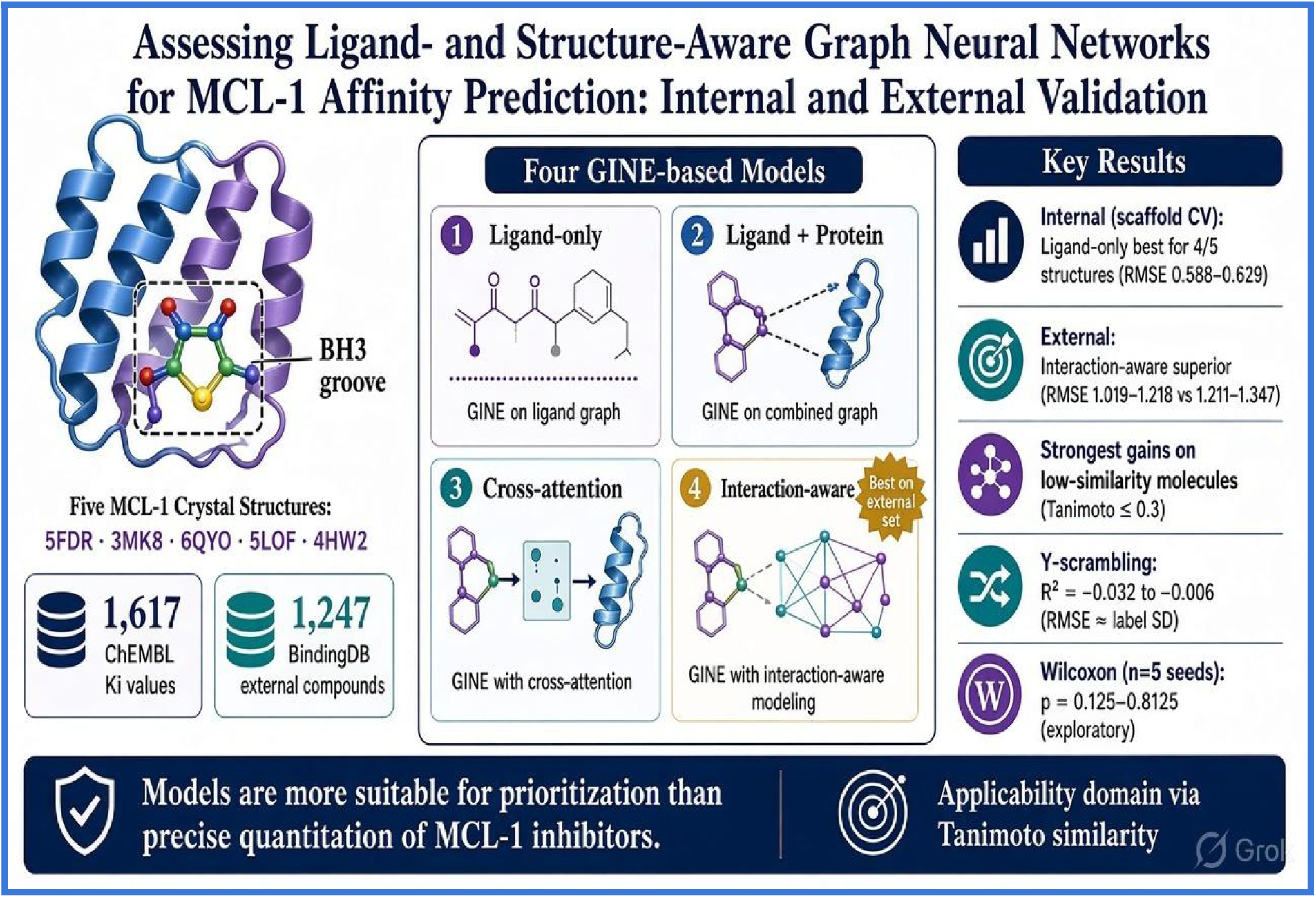

## 1. INTRODUCTION

MCL-1 is a member of the BCL-2 family of proteins that prevent apoptosis by interacting with the pro-apoptotic BCL-2 family members and preventing their actions that promote cell death and increase cell survival (Wang *et al*., 2021). The protein is overexpressed in a variety of tumor types and is associated with treatment resistance, a poor prognosis, and tumor progression (Mohiuddin, 2025; Wang *et al*., 2021; Liu *et al*., 2021). Because of its role in preventing apoptosis at the level of the mitochondrial outer membrane, particularly through the control of the mitochondrial apoptotic pathway, MCL-1 is becoming an attractive target for cancer therapy (Wang *et al*., 2021). A number of MCL-1 inhibitors have been discovered, and some of them are in clinical trials (Wang *et al*., 2021; Liu *et al*., 2021).

Deep learning methods are becoming increasingly widespread in the fields of healthcare and drug discovery, particularly for the prediction of protein-ligand interactions (PLI) (Knutson *et al*., 2022; Shamshirband *et al*., 2021). By estimating key molecular characteristics such as biological activity, potency, and binding affinity, models can aid in the molecular design and increase the efficiency of the drug discovery process via the Quantitative Structure-activity relationship (QSAR) model (Ain *et al*., 2015). In the field of target-ligand interactions, graph convolutional networks (GCNs) have been employed in previous works (Torng and Altman, 2019). For the prediction of PLI, various Graph Neural Network (GNN) architectures have been combined with the interaction reasoning module and 3D structural information (Knutson *et al*., 2022). Since GNNs are capable of handling non-Euclidean data and learning relationships between entities that are at different structural scales, they are particularly well-suited for the task of PLI prediction (Bronstein *et al*., 2017). More recently, improvements in the interpretability of GNNs have allowed for the examination of how input features are used by models for protein representation (Zhang *et al*., 2023; Ingraham *et al*., 2019), protein folding (Stärk *et al*., 2022), protein design (Rudden *et al*., 2022; Krapp *et al*., 2023), and protein–protein interaction prediction (Mohseni *et al*., 2022; Mohseni *et al*., 2023; Krapp *et al.,* 2023).

Graph neural networks (GNNs) are models which learn features from graph data. Models iteratively send messages around a graph to refine features associated with each node (Zhang *et al*., 2020; Wu *et al.,* 2023). These features may then describe how different chemical species interact and further convey details regarding graph and node features. GNNs have been applied to a wide range of disciplines, including protein interfaces, physical systems, disease categorisation and molecular fingerprinting (Zhou *et al*., 2020; Khemani *et al*., 2024). Improvements to model learning have been achieved using graph convolution and attention networks (Gholamzadeh *et al*., 2024; Lakzaei *et al*., 2024).

Motivated by these advances, we aimed to utilise GNNs to model MCL-1-ligand affinity. Doing so would offer a new computational method to assess the potential of MCL-1 inhibitors. As with all novel approaches, it is important to assess both the benefits and drawbacks of the models in relation to experimental results. MCL-1 was chosen as it is a key apoptosis modulator in numerous cancers. It is also a key point of clinical drug resistance. Furthermore, MCL-1 has a well defined BH3 groove to which ligands bind (Leverson *et al.,* 2015; Wang *et al*., 2021). Enough inhibitor and affinity data exist to both train and validate graph models (Leverson *et al*., 2015; Wang *et al*., 2021). Ligands also display a broad range of structures. This allows assessment of whether a model learns generic affinity rules or simply identifies analogues (Burke *et al.,* 2015). Consequently, MCL-1 is a suitable target for a GNN comparison analysis. Ligand graphs can already supply informative data. Although 3D protein-ligand data can be used to further enhance some assessments, such data also adds further levels of complexity to graphs. Thus, this analysis can investigate the extent to which incorporating structural information improves a model’s generalisability - without pre-supposing that greater model complexity will necessarily lead to improved performance (Moesser *et al*., 2022).

## 2. LITERATURE REVIEW

### 2.1. MCL-1 inhibitors

MCL-1 is an anti-apoptotic protein of the BCL-2 family that allows cancer cells to avoid apoptosis (Nelson *et al.,* 2026). It is over-expressed in many hematological and solid tumors, inhibiting pro-apoptotic effectors BAX and BAK (Chen *et al*., 2025). Inhibitors of MCL-1 are small molecule BH3 mimics that can bind into the hydrophobic BH3-binding pocket of MCL-1 (Nelson *et al.,* 2026). BAX/BAK are then displaced and can oligomerise on the mitochondrial membrane, causing release of cytochrome c and initiation of apoptosis (Wang *et al*., 2021; Tantawy *et al*., 2023).

### 2.2. Affinity prediction using GNNs

Graph neural networks (GNNs) predict binding affinity between a biomolecule (e.g., proteins) and a ligand (e.g., drugs). In general, it is composed of four steps:

#### 2.2.1 Ligand Representation

A ligand can be represented by a molecule graph with atoms as nodes and bonds as edges. Each node contains features such as atomic number, degree, formal charge, hydrogen count, aromatics, hybridization and ring. Edge features include type of bond, rings, and stereochemistry. Molecules are converted to graphs using SMILES strings through toolkits like RDKit. Message passing neural networks (MPNN) (Gilmer *et al*., 2017) are applied in order to update hidden states of each node based on messages passed from neighboring atoms. Finally, a readout function provides a molecular-level representation of the molecule. GIN, MPNN, and GAT are commonly used architectures (Fang *et al*., 2025).

#### 2.2.2 Protein Representation

Proteins are often defined using residue graphs where each node represents one residue with edges between residues that are either spatially close or adjacent. The nodes are annotated with properties of the amino acid, including type, physiochemical properties, secondary structure, and solvent accessibility. The edges contain information about distance and orientation. The coordinates are taken either from the Protein Data Bank (PDB) or from AlphaFold2. This GNN approach for protein representation has been used to predict binding affinities (Jiang *et al*., 2020). In their work they created a protein graph using predicted contact maps and a drug graph from the molecule, allowing for features to be extracted using GNNs (Jiang *et al*., 2020). Previously, Nguyen *et al*. (2021) created GraphDTA, which only graphed the drug leaving the protein as a sequence.

#### 2.2.3. Interaction modelling

Graph convolutions, graph attentions, and message passing layers are used together or individually to pool contextual information from neighbors of nodes to generate structural representations (Samudrala *et al*., 2025; Mqawass and Popov, 2024).

#### 2.2.4. Affinity prediction

The learned features are passed through fully connected layers (multi-layer perception units) to produce binding affinity predictions (such as pKd, pKi, ΔG etc.) (Zhang *et al*., 2023; Samudrala *et al*., 2025).

### 2.3. Validation of GNNs for drug discovery

Validation is an important factor for determining the generalisability of models. The most commonly used benchmark is MoleculeNet (Wu *et al*., 2018). MoleculeNet provides a curated list of publicly available data sets along with metrics (classification: ROC-AUC, regression: RMSE) and split methods. Random splitting will give an artificially high result due to structurally related molecules being found in both the training and testing set. A more challenging and realistic method was proposed by Wu *et al*. (2018) - scaffold splitting. This is now the standard method used for out-of-distribution validation. This method leads to overestimation of virtual screening results, as molecules often have high similarity between different scaffolds. For medicinal chemistry-focused models, time-split cross-validation is widely considered the gold standard. The most common validation approaches are holdout, k-fold, and bootstrapping. Cross-validation is particularly useful when there is a limited amount of samples, as each sample will be tested once and variances in scores can be determined (Yang *et al*., 2019; Dablander *et al*., 2023; van Tilborg *et al*., 2022).

## 3. MATERIALS AND METHODS

### 3.1. Data curation

Data for bioactivity against MCL-1 in human myeloid cells (ChEMBL target **CHEMBL4361**) was downloaded from ChEMBL (https://www.ebi.ac.uk/chembl). The data was processed in Python. Only data containing *Ki* values (nM) for a single protein target in *Homo sapiens*, direct binding assay types (type B), with no mutations annotated, were included. Therefore, only affinities for the wild-type protein are included. Data with missing *Ki* values, *Ki* values of 0 or below, missing SMILES, non-exact (=) relationship or a flag in the Data Validity Comment field were excluded. Molecules were standardised in RDKit. The LargestFragmentChooser was used to ensure only the largest fragment was present (removing salts and counterions). Canonical isomeric SMILES strings were generated. Molecules that could not be parsed were removed. *Ki* values were converted to pKi values using the formula:

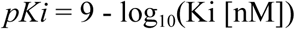

For compounds with multiple values, the median *pKi* value was taken as the label. If there was a standard deviation across replicates of greater than 1.0 log units, the compound was flagged.

### 3.2 Protein Graphs

Five MCL-1 structures from humans (**UniProt Q07820**) from the Protein Data Bank (Berman *et al.,* 2000) were considered. To capture different crystallisation conditions, oligomerisation states and ligand-binding states, the structures 5FDR, 3MK8, 6QYO, 5LOF, and 4HW2 were chosen. Each structure was processed through the pipeline with a random seed of 42.

For 5FDR (chains A-D) and 3MK8 (chain A; chain B was excluded as it corresponds to the endogenous BH3-helix peptide), chains were selected manually. For 4HW2, 5LOF, and 6QYO, chains were selected automatically. Chains corresponding to the DBREF entry for Q07820 (MCL1_HUMAN) and containing 100 or more Cα atoms were selected. For 6O0K (no DBREF entry), all chains containing 100 or more Cα atoms were selected. Therefore, chains A-F were selected for 4HW2, and chain A was selected for 5LOF, 6O0K and 6QYO. Only the first model and standard residues with Cα atoms were considered. If MSE (selenomethionine) residues were present (4HW2, 5LOF, 6QYO), these were converted to methionine. The pipeline is halted if the number of residues in each chain does not match the expected number. In 5FDR, this was set to 155, 149, 143, and 148 residues for chains A-D, respectively (total 595). In other structures, the number of unique Cα atoms in the PDB file was considered.

Residue graphs were generated as undirected graphs. Nodes represent residues. Edges represent pairs of residues with Cα-Cα distances less than or equal to 10.0Å (contact map; Gligorijević *et al*., 2021). The threshold was fixed and not optimised. Edges were added in both directions, and loops were not included. Each node contained 27 features: one-hot encoding of the amino acid (20 features); z-scored physicochemical properties [hydrophobicity (Kyte-Doolittle), polarity, charge, side chain van der Waals surface area, aromaticity, and mutability] and z-scored Cα B-factor. Each edge contained 4 features (Cα-Cα distance and change in x, y and z positions) scaled by dividing by 10.0 Å. All data were checked to be finite. Graphs were generated using BioPython (Cock *et al.,* 2009) and PyTorch Geometric (Fey and Lenssen, 2019). The number of nodes and edges in each graph is shown in Table 1 (section 4.2).

**Table 1.** Summary of MCL-1 protein graphs and ligand pose generation.

| **PDB ID** | **Chains (Residues)** | **Directed Edges** | **Mean Cα B-factor (Å<sup>2</sup>)** | **Reference Ligand** | **Poses** | **Alignment RMSD, median (IQR), Å** | **Train/Val/Test** |
|---|---|---|---|---|---|---|---|
| 5FDR | A-D (595) | 9,994 | 38.8 | 5X3 (44*) | 1,609 | 1.43 (0.65-1.84) | 1,287/160/162 |
| 3MK8 | A (141) | 2,250 | 78.6 | 5X3, transplanted† (44*) | 1,609 | 1.43 (0.65-1.84) | 1,287/160/162 |
| 6QYO | A (513) | 9,532 | 43.7 | JLH (41) | 1,607 | 1.09 (0.26-1.29) | 1,285/160/162 |
| 5LOF | A (514) | 9,560 | 45.7 | 70R (57) | 1,607 | 0.22 (0.09-0.59) | 1,285/160/162 |
| 4HW2 | A-F (902) | 14,716 | 44.4 | 19H (26) | 1,609 | 1.12 (0.56-1.57) | 1,287/160/162 |

\*Atom count of the PDB group, which includes hydrogens for these two entries.
†The ligand for 3MK8 is a grafted pose and so is not native one.

### 3.3 Ligand reference and coordinate check

A ligand reference was used to define the binding site and to generate poses for each structure. For 5FDR, the reference ligand was the largest heteroatom group in chain A. For 4HW2, 5LOF, and 6QYO, the ligand reference was the largest heteroatom group in any of the MCL-1 chains. In these structures, ligands, solvents, buffers, cryoprotectants, detergents, ions, selenomethionine, and groups containing less than 8 heavy atoms were excluded. 3MK8 did not contain a small molecule ligand. Therefore, the 5FDR ligand reference was grafted onto 3MK8 by aligning chain A Cα backbones using Biopython’s PairwiseAligner. The optimal rotation and translation (Kabsch, 1976) were applied. Therefore, the ligand of 3MK8 is a grafted reference pose. To ensure that ligand and protein coordinates were in the same frame, it was checked that all ligand atoms were within 12 Å of a Cα atom. If not, the run was stopped.

### 3.4 Ligand Graphs and Pose Generation

Ligands were processed into a molecular graph using RDKit. Hydrogens were not included as nodes but were included in the atom features. Atom features include atomic number, degree, formal charge, number of hydrogens, valence, explicit valence, atomic weight, radical electrons (8 values), aromatic, ring, chiral centre, implicit hydrogens (4 values), hybridization (SP, SP2, SP3, SP3D, SP3D2), one-hot (5 values), and hydrogen bond donor and acceptor (RDKit BaseFeatures). Bond features include two directed edges. Features include bond type (single, double, triple, aromatic), one-hot (4 values), conjugated, and ring member. Chirality was present in the graph (chiral centre is present/absent), but E/Z is not.

Conformers were generated with ETKDGv3 (up to 5, seed 42, 1 trial). They were hydrogenated and minimised with MMFF (up to 500 iterations). Poses were generated by template matching. The maximum common substructure (MCS) between ligand and reference ligand was found using RDKit ‘FindMCS’. Matching was done with only element similarity at the atoms, no bond order, and only ring atoms matched to ring atoms. MCS was calculated with a time limit of 1s. If 6 or more atom pairs were matched, conformers were rigidly aligned to the matched atoms. The conformer with the lowest RMSD was selected. If less than 6 atom pairs were matched, conformers were aligned to the centroid of the reference ligand, without rotation. Poses with fewer than 6 matched atoms were given a ‘low confidence’ label. Each ligand was processed in a separate process with a time limit of 40s. Ligands that did not generate any conformers, had an error, or timed out were removed. Poses were not minimised within the pocket. Edges were added between all heavy atoms in the ligand and all Cα atoms within 8.0 Å. Edge features contain the distance between these atoms divided by 8.0Å. Node and edge features, heavy atom positions, pKi, replicate SD, measurement count, and SMILES were stored in the graph. Since poses are generated relative to the reference ligand, different sets of graphs will be present for different structures.

### 3.5 Splitting

Molecules containing ligands were divided into 80:10:10 train/validation/test sets based on their Bemis-Murcko scaffolds (Bemis and Murcko, 1996). Scaffolds were only assigned to one set (enforced with an assertion). Scaffolds with more than 50% of the size of the validation set were randomly assigned to train/validation/test sets depending on how much room was left in each set. The remaining available space in train (int(0.8n)), validation (int(0.1n)), and test sets was calculated, and scaffolds were randomly assigned to train/validation/test sets if they were within that size. Five different scaffold splits were obtained using seeds 42, 52, 62, 72, and 82.

### 3.6 Model Design

Four models were trained. All models had identical hyperparameters in their encoders and prediction heads. The hidden size was 128, there were three message-passing layers, and there was 0.1 drop-out. The prediction head had three layers with sizes [256, 64, 1]. For the attention models, there were four attention heads. For the interaction-aware model, there were 16 radial basis functions and an 8.0 Å cutoff. Node features were projected to 128 features. The ligand and protein graphs were passed through three GINE blocks (Xu *et al*., 2019; Hu *et al*., 2020) with edge features. Each block has two layer perceptrons, learned edge feature projection, layer normalisation, ReLU activation, dropout, and residual connection. Separate encoders were used for the ligand and protein.

□Ligand: Only Ligand encoder.
□Ligand + Protein: Average over node features of the protein. Concatenated with pooled ligand features.
□Cross-Attention: Ligand atom embeddings are used as queries. All protein residue embeddings are used as keys and values in an attention operation with four heads. No spatial information is used. The result is added to ligand embeddings, and the result is layer normalised.
□Interaction-Aware: Same as cross-attention, but with distance bias. The atom-residue (Cα) distance in the aligned pose is expanded into 16 Gaussian radial basis functions (0-8 Å). This is passed through a small neural network (16-16-4) to give one bias value per head. Residues further than 8 Å are masked.

Atom embeddings are reduced to masked mean and maximum values. These are concatenated and passed to the prediction head to predict pKi.

### 3.7 Training and Evaluation

Each model variant was trained separately for each scaffold with five seeds. These seeds were used for splitting the scaffolds and to seed the random number generators in Python, NumPy and PyTorch. Deterministic algorithms (cuDNN deterministic) were used. During training and prediction, pKi values were normalised. AdamW was used as optimiser with a learning rate 1×10⁻³, weight decay of 1×10⁻⁵, batch size of 32 and gradient clipping with a maximum norm of 5.0. The loss function was mean squared error, with respect to scaled pKi. If no improvement in validation RMSE was seen after 8 epochs, the learning rate was reduced by half. Training was stopped after 25 epochs (no improvement), 150 epochs, or 25 minutes. Weights with the smallest validation RMSE were recovered. The test set was only used once. Two additional experiments were performed with the same split. The first used a Huber loss (δ = 1.0 pKi units) for the interaction-aware model. The second experiment was a Y-scramble control, in which the labels in training were randomly reassigned to compounds within the training set. This was done with a seed equal to the split seed.

### 3.8 Residual, applicability-domain, and uncertainty analysis

The seed-42 model without ligands (MSE) was applied to the 162 test compounds for each structure. Residuals (experimental value – predicted value, positive means underprediction), and standard deviations (population SD) were calculated. The maximum Tanimoto similarity between test compounds and training set was calculated using Morgan fingerprints (radius 2, 2048 bits) in RDKit. MAE was calculated in similarity classes (0-0.3, 0.3-0.4, 0.4-0.5, 0.5-0.6, 0.6-1.0). The Spearman correlation between max similarity and absolute error was also calculated. To determine predictive uncertainty, 20 stochastic forward passes were used (Monte Carlo dropout). The Spearman correlation between the standard deviation of predictions and absolute error was calculated.

### 3.9 BindingDB external dataset

#### 3.9.1. External data

Human MCL-1 Ki values (**protein ID: Q07820**) were obtained from BindingDB (Liu *et al*., 2025). Of 9,132 total entries, 9,020 were for human MCL-1. Data with censored values (1,468), no SMILES, non-positive *Ki* values, or invalid structures were removed. Remaining structures were standardised using RDKit (largest fragment, canonical isomeric SMILES). The *Ki* values were converted to *pKi* values according to the formula:

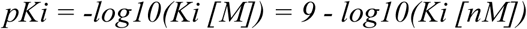

*Ki* values less than 10⁻¹² M (*pKi* > 12) were capped at 10⁻¹² M. Nonfinite values were removed. Median values were calculated for *pKi* values across replicates for each compound to produce a single label for each compound. This resulted in 2,827 unique compounds. Compounds with an InChIKey connectivity block matching any of the 1,617 training compounds in ChEMBL (Zdrazil *et al*., 2024) were removed (1,580 compounds; 55.9%) and 1,247 compounds remained as external data. This means there is no overlap between external and training data at a compound level. Unlike in the ChEMBL data, no filtering of assay types or constructs was performed.

#### 3.9.2. Conformations and Graphs

As in section 3.4, 5 ETKDGv3 conformations (Wang *et al*., 2020) were generated for each compound. Conformations were optimised using MMFF and aligned to the reference ligand in each structure using the MCS algorithm (Dalke and Hastings, 2013) to give the conformation with the smallest RMSD. Therefore, MCS-aligned poses were generated for all 1,247 compounds. Reference ligands were 19H (4HW2), 5X3 (5FDR; transplanted into 3MK8), 70R (5LOF), and JLH (6QYO). Ligand and protein graphs were prepared as in sections 3.2 and 3.4.

#### 3.9.3. Models

Ligand-based and interaction-aware models (MSE) were tested. For all models, training was performed on the five scaffold splits of the 1,617 ChEMBL compounds (section 3.5). The models were trained using the same parameters as in section 3.7. No external data was used during training or model selection. The final predictions were an average of the 5 seed models (Lakshminarayanan *et al*., 2017). For 5LOF, the models from the main study were used. For the remaining five structures, models were retrained using identical code, splits, seeds, and hyperparameters. Internal test RMSE was compared with Table 2.

**Table 2.** Internal test RMSE of the four GINE variants, and the per-seed comparison of ligand-only versus interaction-aware (MSE) models*.

| **PDB ID** | **Ligand-only** | **Ligand + Protein** | **Cross-attention** | **Interaction (MSE)** | **Interaction (Huber)** | **Seeds with higher RMSE for interaction-aware (MSE)** | **Wilcoxon p (two-sided, exact)** |
|---|---|---|---|---|---|---|---|
| 5FDR | 0.639 ± 0.101 | 0.625 ± 0.061 | 0.632 ± 0.059 | 0.715 ± 0.017 | 0.729 ± 0.015 | 4/5 | 0.1875 |
| 3MK8 | 0.601 ± 0.047 | 0.636 ± 0.043 | 0.618 ± 0.068 | 0.691 ± 0.084 | 0.666 ± 0.057 | 5/5 | 0.0625 |
| 6QYO | 0.629 ± 0.034 | 0.664 ± 0.075 | 0.647 ± 0.051 | 0.703 ± 0.082 | 0.687 ± 0.055 | 4/5 | 0.1875 |
| 5LOF | 0.617 ± 0.033 | 0.651 ± 0.046 | 0.654 ± 0.079 | 0.684 ± 0.078 | 0.710 ± 0.073 | 4/5 | 0.125 |
| 4HW2 | 0.588 ± 0.048 | 0.616 ± 0.056 | 0.617 ± 0.054 | 0.660 ± 0.038 | 0.625 ± 0.041 | 5/5 | 0.0625 |

*\*RMSE values are based on the 5 scaffold partitions (seeds 42, 52, 62, 72 and 82). ‘Seeds with higher RMSE’ indicates how many times the MSE model (interaction-aware) produced a larger test RMSE than the ligand-only model. The Wilcoxon p-value is for a two-sided exact test of the signed ranks of the 5 pairs of RMSE results.*

### 3.10. Performance assessment and Statistical Analysis

#### 3.10.1. Assessment: Assessment

Models were assessed using RMSE and MAE (in pKi), and R² (scikit-learn). Correlation coefficients were also calculated (Pearson, r; and Spearman, ρ; SciPy). Bias was defined as the difference between predicted and experimental pKi (negative values show under-prediction) and is of opposite sign to the residuals (section 3.8).

#### 3.10.2. Internal assessment (ChEMBL)

Data is presented as the mean ± standard deviation of the 5 scaffold divisions (seeds 42-82) for all 4 models. Spearman correlations (section 3.8) are for illustrative purposes only.

#### 3.10.3. External assessment (BindingDB)

External assessment data was the average of the 5 seed models. 95% percentile bootstrap confidence intervals were generated using 1000 bootstrap samples of compounds (seed 42; Efron and Tibshirani, 1994). Both models were assessed on the same bootstrap samples, and a paired difference in RMSE (interaction-aware – ligand-only) was calculated. For each structure, the ligand-only and interaction-aware models (MSE) were compared in two ways: firstly, by counting how many seeds produced a greater RMSE for one model compared to the other. Secondly, a two-tailed exact Wilcoxon signed-rank test was performed on the five paired seed RMSE values (Wilcoxon, 1945). Significance was set at α=0.05, and no multiplicity adjustment was made. Pairwise assessment was not undertaken for the other models. Confidence intervals depend on the external compound selection. Seed numbers and the Wilcoxon test were used to assess the effect of training. Errors were then divided into groups based on the highest Tanimoto similarity to ChEMBL compounds (calculated using Morgan fingerprints; radius = 2; 2048 bits; Rogers and Hahn, 2010) in the following similarity ranges: ≤0.3, 0.3-0.4, 0.4-0.5, 0.5-0.6, and >0.6. All 6 structures were assessed on the same set of compounds and so are not truly independent.

### 3.11. Software

Analyses were performed using Python 3.13 along with PyTorch and PyTorch Geometric 2.8.0 (Fey and Lenssen, 2019), RDKit (version 2026.3.6 for 3MK8,4HW2, 5LOF ChEMBL notebooks; version 2026.9.1 for 6QYO, and version 2026.9.2 for 5FDR ChEMBL and all other external-validation notebooks), Biopython 1.88 (Cock *et al*., 2009), and NumPy, pandas, SciPy and scikit-learn. Python, NumPy and PyTorch all had their random seed values locked. cuDNN was also switched into a deterministic mode.

## 4. RESULTS

### 4.1 Data Curation

A total of 3,281 compounds had Ki values in nM. The target, organism, assay type, and wild-type filters resulted in no compounds being removed from the dataset. After filtering, 3,279 compounds remained with positive Ki values, 2,146 compounds had an exact (=) relationship, and 2,118 compounds had no validity flags, with valid SMILES. Aggregating the data using the median gave 1,617 unique compounds. The majority of compounds had only one measurement (median = 1, max = 19). However, 28 compounds with a standard deviation of replicates greater than 1 unit of pKi were retained but marked. The mean pKi value was 7.03 with a standard deviation of 1.63. The range of pKi values was 3.67 to 11.00 (approximately 0.2mM to 0.01nM) (Figure 2).

**Figure 2.**
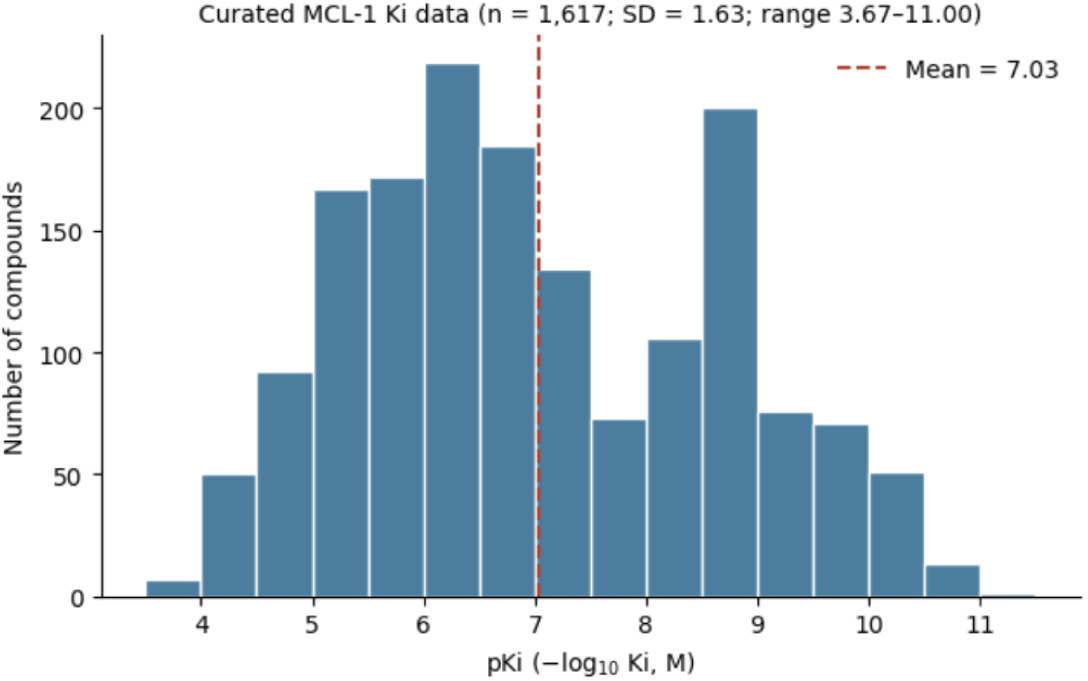
Distribution of *pKi* values for the 1,617 curated MCL-1 compounds (mean 7.03, SD 1.63, range 3.67–11.00).

### 4.2. Protein graphs, reference ligands, and poses

Graphs were constructed for all five structures (141–902 nodes). Both node and edge attributes existed and were finite. Edge attributes were normalised to the interval [−1, 1] (Table 1).

The average Cα B-factor varied between 38.8 and 78.6 Å² (3MK8). For 4HW2, the real mean Cα B-factor was 44.4 Å² (range 1.00-96.3 Å²). Some of the atoms in 4HW2, including the Cα atoms of Gly311 in chains B and F, are assigned an exact B factor value of 1.00. This is a recognised default or placeholder value and is not indicative of a structure’s general flexibility. There were 2.5% (362/14,716) of 4HW2’s edges which linked residues from different chains. Each chain had 149 –151 resolved residues (of a total of 153 in the SEQRES entry), with one missing section (A199-202) in chain A.

Reference ligands for each structure are detailed in Table 1. The ligand for 3MK8 is a grafted pose and so is not native. The distance between atoms of each reference ligand and the nearest residue ranged from 3.2–3.8 Å (minimum) to 6.4–7.4 Å (maximum). This is well under the 12 Å validation cut-off and so demonstrates that both ligand and protein coordinates are defined in the same reference frame.

Ligands conformations were generated and successfully superimposed for 5FDR, 3MK8 and 4HW2 (total of 1,609) and for 5LOF and 6QYO (total of 1,607). Centroid superposition was not necessary. Median MCS superposition RMSD values were 0.22 Å for 5LOF and 1.09-1.43 Å for the other structures. Training, validation and test data were divided into subsets of 1,287/160/162 (1,609 ligands) or 1,285/160/162 (1,607 ligands) following scaffold division. There was no overlap of scaffolds between the training, validation and test data.

### 4.3 Model performance

The overall internal test RMSE values obtained were between 0.588 and 0.729. All models achieved strong correlation (Pearson: 0.895-0.934; Spearman: 0.853-0.914). Four out of five structures demonstrated that the ligand-only model provided the best average performance (Table 2). However, for 5FDR, the ligand+protein (RMSE: 0.625 ± 0.061) and cross-attention (RMSE: 0.632 ± 0.059) models performed slightly better than the ligand-only model (0.639 ± 0.101) (Table 2). For the remaining four structures, the ligand + protein and cross attention models all had larger RMSEs than the ligand-only model: by 0.028-0.035 and 0.017-0.037 respectively (Table 2 for the difference in their average RMSEs). These are comparable to the seed-to-seed standard deviations (0.033-0.079). The interaction-aware model with MSE loss consistently had larger RMSE than the ligand-only model (by 0.067-0.090) and for at least four of the five seeds within each structure (indeed all five for both 3MK8 and 4HW2). The two-tailed Wilcoxon signed-rank p-values were 0.0625-0.1875 (Table 2), and so were never significant at the 0.05 level. Using the Huber loss function enhanced the interaction-aware model’s performance for 3MK8, 4HW2 and 6QYO, but reduced its performance for 5FDR and 5LOF. The ligand-only model also produced different RMSE results for each structure (0.588-0.639). This may be due to the fact that each crystal structure can accommodate a (slightly) differing collection of compounds.

Test performance was random in the Y-scrambling control, where the interaction-aware model’s training labels were randomly switched. Across the five structures, R² ranged from −0.032 to −0.006, and the RMSE (1.641–1.647) was nearly identical to the SD of the *pKi* labels (1.63). The model does not recover activity from random correlations, as evidenced by the mean Pearson r (−0.12 to 0.07) and Spearman ρ (−0.09 to 0.12) being around zero and varying greatly between seeds (SD 0.32–0.46).

### 4.4. Residuals, applicability domain, and uncertainty

Within the ligand-only seed-42 models, mean residuals were positive for all models (0.042-0.221 pKi) (Table 3). Test sets were also highly similar to training sets; 83-86% of compounds had a maximum Tanimoto similarity of >0.6. Only 7-8 (4-5%) of the 162 test compounds had similarities of <0.5, and at most two compounds had a similarity of ≤0.3. There was no obvious pattern in the small number of compounds with low similarity (7–8 per structure with similarity ≤ 0.5; bin MAE 0.213–1.125). However, this is not large enough to produce a statistically valid estimate. For all structures, MAE was higher in compounds with 0.5-0.6 similarity than in those with >0.6. Absolute error had a negative correlation with maximum similarity for all models (Spearman **ρ**= −0.344 to −0.075).

**Table 3.** Seed-42 ligand-only model: residuals, correlations with absolute error and MAE by similarity (n = 162).

| **PDB ID** | **Residual Mean** | **Residual SD** | **Spearman (max similarity, abs. error)** | **Spearman (MC-dropout SD, abs. error)** | **MAE, similarity 0.5-0.6 (n)** | **MAE, similarity 0.6-1.0 (n)** |
|---|---|---|---|---|---|---|
| **5FDR** | 0.128 | 0.665 | -0.344 | 0.337 | 0.866 (14) | 0.492 (140) |
| **3MK8** | 0.138 | 0.659 | -0.291 | 0.186 | 0.865 (14) | 0.475 (140) |
| **6QYO** | 0.042 | 0.585 | -0.075 | 0.156 | 0.526 (20) | 0.390 (135) |
| **5LOF** | 0.221 | 0.559 | -0.222 | 0.148 | 0.636 (20) | 0.422 (135) |
| **4HW2** | 0.130 | 0.655 | -0.303 | 0.303 | 0.863 (14) | 0.480 (140) |

All models showed positive correlation between MC-dropout SD and absolute error (ρ = 0.148-0.337) (Table 3). As there were only 162 test compounds, correlations under ∼0.15 are not significantly different from zero. Indeed, one model achieved an exactly non-significant value (5LOF; ρ = 0.148) and another was just above this (6QYO; ρ =0.156).. Thus, at best, MC-dropout SD provides only limited information about error.

### 4.5. External validation

#### 4.5.1. External data

Of the 1,247 external compounds, 856 (68.6%) had an external similarity of 0.3 or less (compared to the ChEMBL set) and 301 (24.1%) had an external similarity of more than 0.6. 83-86% of the data (between 135-140 of 162) within the internal validation sets also had similarity of > 0.6 (section 4.4). External compounds had a mean pKi value of 7.19 (median = 6.70, SD = 1.76, range between 1.38 and 11.40, none at the cap 0f 12), compared with 7.03 (SD 1.63; range between 3.67 and 11.00) for the curated ChEMBL set (section 4.1).

#### 4.5.2. External results

The ligand-only models achieved an external RMSE of 1.211-1.347 (mean = 1.257), whereas the interaction-aware models obtained a lower external RMSE of 1.019-1.218 (mean = 1.130) (Table 4). Internal models had lower RMSE’s (ligand-only: 0.588-0.639; interaction-aware: 0.660-0.715) (Table 2). R² values for ligand-only models were between 0.412 and 0.524 and for the interaction-aware models, it was between 0.519 and 0.663. Correspondingly, Pearson correlation coefficients (r) were 0.702-0.737 and 0.745-0.821, whereas Spearman’s ρ was 0.715-0.769 and 0.727-0.813 (Table 4). All models had a negative predictive bias (predicted vs. observed). Within each structure, the interaction-aware models consistently achieved a lower RMSE, greater R² value and greater Pearson r value than the ligand-only model. The difference in RMSE between the models, for each structure, ranged from 0.010-0.231 (Table 5). The 95% percentile bootstrap confidence interval for the difference in RMSE scores (ΔRMSE) did not include zero for four of the five structures. However, it did include zero for 5FDR. In addition, the interaction-aware model achieved a lower Spearman’s ρ for 3MK8 and 5FDR. Highest performing was the 5LOF interaction-aware ensemble (RMSE = 1.019, R² = 0.663, r = 0.821, ρ = 0.813).

**Table 4.** External performance of the five-seed ensembles on the BindingDB set (n = 1,247)*.

| **Structure** | **Model** | **External RMSE(95% CI)** | **R<sup>2</sup>** | **Pearson r** | **Spearman ρ** | **Bias** |
|---|---|---|---|---|---|---|
| **5FDR** | Ligand-only | 1.228 [1.181, 1.278] | 0.511 | 0.737 | 0.769 | -0.276 |
|  | Interaction-aware | 1.218 [1.170, 1.265] | 0.519 | 0.749 | 0.727 | -0.357 |
| **3MK8** | Ligand-only | 1.241 [1.194, 1.290] | 0.501 | 0.727 | 0.756 | -0.291 |
|  | Interaction-aware | 1.213 [1.163, 1.263] | 0.523 | 0.745 | 0.738 | -0.295 |
| **6QYO** | Ligand-only | 1.257 [1.209, 1.307] | 0.488 | 0.724 | 0.734 | -0.332 |
|  | Interaction-aware | 1.084 [1.043, 1.129] | 0.619 | 0.791 | 0.782 | -0.133 |
| **5LOF** | Ligand-only | 1.211 [1.164, 1.259] | 0.524 | 0.737 | 0.766 | -0.218 |
|  | Interaction-aware | 1.019 [0.974, 1.062] | 0.663 | 0.821 | 0.813 | -0.062 |
| **4HW2** | Ligand-only | 1.347 [1.297, 1.402] | 0.412 | 0.702 | 0.715 | -0.496 |
|  | Interaction-aware | 1.116 [1.072, 1.162] | 0.596 | 0.782 | 0.781 | -0.208 |

\*Values are for the ligand-only and interaction-aware models trained on each structure; RMSE is shown with its 95% percentile bootstrap confidence interval. Bias = predicted − observed. Internal test RMSE for the same models is given in Table 2.

**Table 5.** Interaction-aware versus ligand-only ensembles: paired comparison and RMSE by similarity to the training set (ligand-only → interaction-aware).

| **Structure** | **ΔRMSE (95% CI)** | **Seeds with lower interaction-aware RMSE** | **Wilcoxon p** | **RMSE, similarity ≤ 0.3 (n=856)** | **RMSE, similarity > 0.6 (n=301)** |
|---|---|---|---|---|---|
| **5FDR** | -0.010 [-0.035, +0.016] | 3/5 | 0.8125 | 1.377→1.349 | 0.751→0.806 |
| **3MK8** | -0.028 [-0.052, -0.004] | 3/5 | 0.6250 | 1.382→ 1.356 | 0.776→0.779 |
| **6QYO** | -0.172 [-0.198, -0.145] | 4/5 | 0.1250 | 1.403→ 1.177 | 0.773→ 0.811 |
| **5LOF** | -0.192 [-0.220, -0.165] | 4/5 | 0.1875 | 1.346→ 1.100 | 0.774→ 0.765 |
| **4HW2** | -0.231 [-0.264, -0.199] | 4/5 | 0.1250 | 1.533→1.193 | 0.734→ 0.793 |

#### 4.5.3. Seed variation and compound similarity

External RMSEs were highly variable between different seeds. For ligand-only models, they ranged from 1.038 to 1.650, and for interaction-aware models, they ranged from 1.001 to 1.376 **(Supplementary table…..).** The ensemble model always performed better (had a lower RMSE) than the average individual seed result. On the external data set, for four out of five seeds, the interaction aware model performed better than the ligand only model on 4HW2, 5LOF and 6QYO, and for 3 out of 5 on 3MK8 and 5FDR (Table 5). However, these results were not statistically significant (two-sided exact Wilcoxon signed-rank test, p = 0.125-0.8125). As there are only 5 pairs of results, the lowest possible p-value is 0.0625 and therefore these tests are merely exploratory. Error was highly influenced by the similarity of compounds to the training data. Compounds with similarity > 0.6 to the training set had an external RMSE of 0.73-0.81 for both models. Here, the interaction-aware model performed marginally less well for 4/5 structures (except for 5LOF). Compounds with similarity ≤ 0.3 had a greater external RMSE (ligand-only: 1.35-1.53; interaction-aware: 1.10-1.36). For these compounds the interaction-aware model had the lowest RMSE for all 5 structures (Table 5).

## 5. DISCUSSION

### 5.1. Principal findings

On scaffold split ChEMBL data, augmenting a ligand graph with protein and template-based ligand pose information failed to enhance MCL-1 *pKi* prediction. However, on external BindingDB data, the interaction-aware model had the lowest RMSE (1.019–1.218 versus 1.211–1.347 for ligand-only; Table 4). The GINE encoder and its hyperparameters were identical for all models in a given structure, therefore variation between these models is a result of the information they are presented with.

In four out of five structures, the ligand-only model had the lowest mean RMSE with 5FDR as the exception. Variability in the models’ performance due to the shared protein embedding and cross-attention mechanisms was within seed to seed SD. Of all models, only the interaction-aware model incorporated the aligned ligand pose and it was consistently less accurate (Tables 2). Similar ligand-only baselines are also available for other protein-ligand data-sets (Yang *et al*., 2020; Volkov *et al*., 2022). Biases within data can also produce good model performance without the model having to learn any interaction information (Sieg *et al*, 2019; Chen *et al,* 2019). There was no uniform influence of the Huber loss function. RMSE values in the Y-scramble control were comparable to the label SD (R² = −0.032 to −0.006). This shows that the models are capturing real SAR information and are not picking up on data partitioning or descriptor artefacts (Rücker *et al*., 2007; Tropsha, 2010). Only the interaction-aware model was subjected to this test. Externally, while the models still retained good discriminatory power, their RMSE was 1.5-2.3x greater than internal RMSE. Crucially, the ranking of models was inverted with the interaction-aware ensemble displaying a lower RMSE than the ligand-only ensemble in all five structures (Tables 4 and 5). This is also consistent with an overly optimistic internal assessment of performance (Sheridan, 2013), as well as with declining accuracy when the similarity between the test and training data decreases (Sheridan *et al*., 2004).

### 5.2. Why protein and pose information did not help internally

Below are some hypotheses which may hold.

1. *Within a one-target set, the protein is static.* Therefore, the protein vector is a static bias and, lacking spatial information, cross-attention can only amplify/de-emphasize ligand information. Protein-sensitive models are typically trained on multiple proteins, and so protein identity is informative (Jiang *et al*., 2020; Moesser *et al.,* 2022; Samudrala *et al*., 2025).
2. *Conformations.* The conformations are hard MCS templates and no docking, minimisation or collision assessment is applied (Table 1). Consequently, ligand-residue distances largely depend on which atoms are aligned to the template.
3. *Data volume.* Data volume is limited and there is much duplication, 83–86% of test compounds had a close analogue (Tanimoto > 0.6) in the training set (section 4.4). A similarity above 0.6 is not near-identical. Thus, a ligand encoder can utilise analogues to make predictions (Volkov *et al*., 2022). In line with this, ligand- or protein-only atomic convolutional networks were no better than complex-based networks on PDBbind (Yang *et al.,* 2020).
4. *Label imperfection.* Different Ki values are approximately 0.5 pKi units apart (Kramer et al., 2012). Combining different sources further introduces label noise (Landrum and Riniker, 2024). Thus, the likely substantial non-reducible error in our test RMSE (0.59-0.73) may obscure minor structural improvements.

### 5.3. External validation

For the internal validation, 2 (1.2%) of the 162 test compounds had a maximum similarity to the training set of ≤0.3 (seed-42). Conversely, 856 (68.6%) of the 1247 external compounds fell into this category. Models become less accurate the less they resemble the training data (Sheridan *et al,* 2004; Netzeva *et al*., 2005; Tropsha, 2010). External compounds with similarity >0.6 had external RMSE (0.73-0.81) comparable to internal results. For compounds with ≤0.3 similarity, however, error was larger (1.10-1.53). Apart from domain shift, the lack of assay and construct filtering in BindingDB likely exacerbates the in-house/external discrepancy (Kramer *et al*., 2012; Landrum and Riniker, 2024). External validation RMSEs were on average between 0.03 and 0.09 lower than those of the individual seed models. Thus, in many cases the difference between internal and external validation results is even greater. An RMSE of ∼1 pKi represents a 10-fold error in Ki, and therefore these models are more appropriate for ranking compounds than for predicting potency.

The benefits of the interaction-aware model were evident for compounds with low similarity, where there is no opportunity to recall similar compounds (Volkov *et al*., 2022). We are, however, cautious in our conclusions. Since each compound is associated with just one protein graph, the only compound-related information the model can encode is the template conformation. Without both random and static pose models it is not possible to determine whether the model has learnt protein-ligand interactions or whether the benefit is due to greater model complexity and/or improved regularisation. There was substantial benefit for 4HW2, 5LOF and 6QYO (0.172 - 0.231). By contrast, 3MK8 and 5FDR (which both used the 5X3 template) showed only slight improvement (0.028 and 0.010). Among the models, 5LOF showed the best external RMSE (1.019) and also produced the lowest median MCS RMSD (0.22 Å). The greatest enhancement in comparison to the ligand-only model was shown by 4HW2 (ΔRMSE −0.231). The median alignment RMSD for this structure (1.12 Å) was comparable to that of the rest (1.09-1.43 Å). As there are only five structures, it is not possible to deduce any correlation between model pose and enhancement. Firstly, Wilcoxon analysis at the seed level was not significant. Secondly, bootstrapping relates solely to external compound resampling. Finally, the five structures were analysed using the same set of compounds and so are not independent. Overall, all ensembles underestimated. This was in the same direction as the positive in-house residuals (actual value – predicted value; Table 3). Aggregation to the training mean is potentially responsible. Investigation into whether bias was introduced due to differences in potency was not performed.

### 5.4. Applicability domain and uncertainty

Although scaffold division is more complex than random division (Wu *et al*., 2018), it can also prove inaccurate at predicting performance for new chemotypes (Guo *et al*., 2024). As shown by external evaluation, internal RMSE is also overly optimistic for new chemistry. The anticipated negative correlation between similarity and error was observed internally (section 4.4). Only 7–8 compounds per structure showed a similarity of < 0.5, and the association was weak to moderate. In addition, MC-dropout was variable as an error measure. Furthermore, as dropout variance is not a well-calibrated measure (Gal and Ghahramani, 2016), MC-dropout was found to be the poorest error measure in a study comparing different approaches for molecular property prediction (Scalia *et al*., 2020). For four out of five models (excluding 6QYO), the absolute Spearman correlation between absolute error and maximum similarity (ρ = 0.075-0.344) was as large or larger than that between absolute error and MC-dropout SD (ρ = 0.148-0.337). In addition, the maximum similarity is also considerably less computationally intensive to determine. Therefore, it is an appropriate value to include for each model prediction (Sheridan *et al*., 2004; Liu and Wallqvist, 2019). However, the two correlations were not compared.

### 5.5. Limitations and future work

#### 5.5.1. Limitations

Several limitations qualify these conclusions.

*(i) Structural input.* Ligand poses were template (MCS) alignments to a single crystal ligand, without docking or refinement, and each pose was fixed; the 3MK8 ligand was transplanted from 5FDR. The protein graphs contained the whole crystallised construct (141–902 residues) in a single embedding. The 6QYO and 5LOF graphs include the MBP fusion partner (about 149 of 513–514 residues are MCL-1; Clifton *et al*., 2015), which may dilute pocket-specific information. In 4HW2, 2.5% of edges link residues from different chains and reflect crystallographic assembly.
*(ii) Data.* Only exact Ki values were analysed, and inter-publication variability remains. In addition, ChEMBL cross-referencing was performed at the compound level and not at the scaffold level.
*(iii) Design.* The Y-scramble control was applied only to the interaction-aware model, and only the ligand-only and interaction-aware models were validated externally. The external-validation models were not identical to the primary ablation models (Table 2): the 5FDR (seven of ten models), 6QYO and 5LOF (all ten) models were retrained, whereas 3MK8 and 4HW2 used saved checkpoints. Their internal test RMSE differed from Table 2 by up to 0.06 (by more than 0.03 for 5FDR, 3MK8 and 6QYO). No fingerprint or nearest-neighbour baseline and no pose-shuffled control was evaluated. Five seeds limit statistical power, and the five structures were evaluated on the same compounds and are therefore not independent.

#### 5.5.2. Future work

Future studies should:

i. develop both fingerprint and nearest-neighbour baselines for the same data partitions;
ii. establish both random and consistent pose control experiments to assess if the external gain is pose-dependent;
iii. utilise docked and/or novel complexes and protein graphs that are confined to pockets;
iv. perform multi-fold cross-validation, alongside matched testing and more challenging clustering-derived data partitions (Guo *et al*., 2024); and
v. investigate the effects of pre-training on bigger molecular data (Hu *et al*., 2020), multi-target learning and activity cliff investigation (Tilborg *et al*., 2022).

## 6. CONCLUSION

Four models (ligand, ligand+protein, cross-attention and interaction-aware) were investigated to analyse their performance in predicting MCL-1 *pKi* values for a set of hand-curated ChEMBL compounds (N=1,617). Five crystal structures were examined with super-imposed ligands and five scaffold splits. Of the five structures, the ligand-only model had the lowest mean RMSE (0.588–0.639) compared with 0.660–0.715 for the interaction-aware model (MSE loss). Furthermore, the interaction-aware model performed less effectively than the ligand-only version. Label Y-scrambling on this model led to random predictions. Neither protein- nor ligand-conformation-specific information provided additional dependable information for single target prediction; this is consistent with prior findings (Yang *et al*., 2020; Volkov *et al*., 2022). The five seed ensembles maintained the relative order of the 1,247 BindingDB compounds not included within the training data (Spearman ρ 0.72-0.81). Yet, compared to the training data, the ensembles’ predictive accuracy declined (ligand-only: 1.21-1.35; interaction-aware: 1.02-1.22), particularly for low similarity compounds. Unlike internally, the interaction-aware ensemble out-performed the ligand-only counterpart for all five structures, and for four of these, the confidence interval for the difference between the two ensembles did not contain zero. Nevertheless, the improvement in performance ranged widely (0.01-0.23), and was not statistically significant at the seed level (Wilcoxon p=0.125-0.8125). Without further experimentation, it is therefore not possible to ascertain if the models have indeed learnt about protein-ligand interactions. Alongside a similarity-based applicability domain assessment, and careful consideration of very low similarity compounds, these models are more appropriate for ordering and selecting MCL-1 compounds rather than for predicting activity. Baseline models, along with pose shuffles and docked/empirically derived conformations (section 5.5) should be used to investigate whether incorporating structural information enhances a model’s capacity to extrapolate to new chemistry. This is pertinent as there is current research into designing MCL-1 inhibitors (Wang *et al*., 2021).

## Supporting information

file:///Users/shallysultanachoudhury/Desktop/bioRxiv/Supplementary%20Tables%20and%20Figures.pdf

## Data Availability

Bioactivity data was sourced from ChEMBL and BindingDB (accessed 5th June, 2026). Crystallographic information is accessible via the Protein Data Bank (5FDR, 3MK8, 6QYO, 5LOF, 4HW2). Curated data and analysis can be found in the supplementary information and/or on GitHub.

## Code Availability

The code used in this study is available at “https://github.com/Shally786-bot/mcl1-gnn-ligand-structure-aware-affinity-prediction/”

## Author Contributions

S.S.C. conceived and designed the study, curated the data, developed the code, performed the analysis and wrote the original draft. E.N. supervised the work, reviewed and edited the manuscript, and provided guidance on the study design and interpretation. Both authors approved the final manuscript.

## Funding Statement

No funding was available for this work.

## Conflict of Interest

The authors declare no conflict of interest.

## Acknowledgement

The authors are grateful to Mr Shekhar Suman, CEO, Biotecnika Info Labs Pvt Ltd, Bangalore, India for providing the internship opportunity on GNN. The authors are also grateful to Claude.ai for debugging some of the codes and grok.ai for helping with the graphical abstract. For preparation of the supplementary tables, the help of claude.ai was sought to organise the data, which was later on verified manually.

## Notes

https://github.com/Shally786-bot/mcl1-gnn-ligand-structure-aware-affinity-prediction

https://www.ebi.ac.uk/chembl/

https://www.bindingdb.org/

https://www.rcsb.org/structure/5FDR

https://www.rcsb.org/structure/3MK8

https://www.rcsb.org/structure/6QYO

https://www.rcsb.org/structure/5LOF

https://www.rcsb.org/structure/4HW2

### Competing Interest Statement

The authors have declared no competing interest.

