## Supplementary material for "Evaluating Ligand- and Structure-Aware Graph Neural Networks for MCL-1 Affinity Prediction: Internal and External Benchmarking": file:///Users/shallysultanachoudhury/Desktop/bioRxiv/Supplementary%20Tables%20and%20Figures.pdf

**Table S1. Data curation flow***

| Dataset | Step | Records remaining | Comment |
| --- | --- | --- | --- |
| ChEMBL (ChEMBL4361) | Raw export | 10,772 | All activity types |
| | Standard type Ki, units nM | 3,281 | Target, organism (H. sapiens), single protein, binding assay (B) and wild-type filters removed 0 further records |
| | Valid positive Ki and SMILES present | 3,279 | 2 records removed (Ki ≤ 0 or missing) |
| | Exact relation ("=") only | 2,146 | 1,133 censored (<, >, ≤, ≥) records removed |
| | No Data Validity Comment flag | 2,118 | 28 flagged records removed |
| | Valid, parsable SMILES (largest fragment) | 2,118 | 0 records removed |
| | Median-aggregated by canonical SMILES | 1,617 compounds | Median replicates 1 (max 19); 28 compounds with replicate SD > 1.0 pKi retained and flagged |
| BindingDB | Raw records | 9,132 | |
| | UniProt primary ID Q07820 (human MCL-1) | 9,020 | 112 records with another primary target-chain ID removed |
| | Ki value reported | 4,929 | 4,091 records without a Ki value removed |
| | Exact values only | 3,461 | 1,468 censored (<, >) records removed |
| | Positive Ki | 3,461 | |
| | Valid SMILES | 3,459 | 2 records removed |
| | Median-aggregated by canonical SMILES | 2,827 compounds | pKi capped at 12 (none reached the cap; maximum 11.40) |
| | InChIKey connectivity block matches a ChEMBL training compound | 1,247 external compounds | 1,580 (55.9%) compounds removed |

**The ChEMBL steps count records (measurements), not compounds, until aggregation. The BindingDB filter is on the UniProt primary ID of target chain 1; no construct or assay-type filtering was applied.*

**Table S2. Protein structures, reference ligands and pose generation**

| **PDB** | ***Resolution (Å)*** | ***Chains (residues)*** | ***Nodes*** | ***Direct edges*** | ***Cα B-factor, mean (range) $Å^2$*** | ***Reference ligand*** | ***Ligand group atoms*** | ***Min–max ligand-to-nearest-Cα (Å)*** | ***Poses (all MCS-aligned)*** | ***MCS RMSD, Å: mean ± SD; median (IQR); range*** | ***MCS size (atoms): median (IQR); range*** |
|---|---|---|---|---|---|---|---|---|---|---|---|
| 5FDR | 2.60 | A–D (155/149/143/148) | 595 | 9,994 | 38.8 (15.1–92.7) | 5X3 (chain A) | 44 | 3.4–7.2 | 1609/1,617 | 1.3 ± 0.72; 1.43 (0.65–1.84); 0.02–3.59 | 16 (10–31); 7–44 |
| 3MK8 | 2.32 | A (141) | 141 | 2,250 | 78.6 (32.5-149.6) | 5X3, transplanted from 5FDR | 44 | 3.5–7.1 | 1609/1,617 | 1.3 ± 0.72; 1.43 (0.65–1.84); 0.02–3.59 | 16 (10–31); 7–44 |
| 6QYO | 2.10 | A (513) | 513 | 9,532 | 43.7 (26.85-107.14) | JLH (chain A) | 41 | 3.8–7.1 | 1607/1,617 | 0.84 ± 0.53; 1.09 (0.26–1.29); 0.02–2.5 | 11 (10–11); 7–41 |
| 5LOF | 2.20 | A (514) | 514 | 9,560 | 45.7 (30.1–107.3) | 70R (chain A) | 57 | 3.2–7.4 | 1607/1,617 | 0.43 ± 0.45; 0.22 (0.09–0.59); 0.01–3.61 | 10 (10–11); 7–57 |
| 4HW2 | 2.80 | A–F (149/151/150/151/151/150) | 902 | 14,716 | 44.4 (1.00–96.3) | 19H (chain A of six) | 26 | 3.6–6.4 | 1609/1,617 | 1.09 ± 0.62; 1.12 (0.56–1.57); 0.03–2.64 | 13 (10–24); 6–26 |

*Resolutions from RCSB PDB entries. 3MK8: chain B (stabilised MCL-1 BH3 peptide) excluded; chain A was superposed on 5FDR chain A over 141 Cα pairs (RMSD 1.18 Å) and the 5X3 pose transplanted. Because the same reference ligand (and same RDKit seed) is used, 5FDR and 3MK8 have identical MCS-alignment statistics. 4HW2: 362/14,716 edges (2.5%) are inter-chain; residues 200–201 of chain A are unresolved (internal gap between A199 and A202, Cα–Cα 7.09 Å; no sequential edge across the gap); SEQRES = 153 per chain; Gly311 Cα in chains B and F carries B =*

*1.00 in the deposited file. 6QYO and 5LOF are MBP–MCL-1 fusion constructs (MCL-1 = UniProt Q07820 residues 173–321, 149 residues). Mean Cα B-factors for 3MK8 and 6QYO are from the stored graphs (raw ranges not printed). Ligand group atom counts are PDB HETATM lines of the reference group; the maximum MCS size equals this count for every structure.*

**Table S3. Internal scaffold-split test performance of all models (mean ± SD over five scaffold splits, seeds 42, 52, 62, 72, 82)**

| PDB | Model | RMSE | MAE | $R^2$ | Pearson r | Spearman ρ |
|---|---|---|---|---|---|---|
| 5FDR | Ligand-only | 0.639 ± 0.101 | 0.488 ± 0.074 | 0.840 ± 0.057 | 0.924 ± 0.026 | 0.901 ± 0.027 |
| | Ligand + protein | 0.625 ± 0.061 | 0.479 ± 0.055 | 0.849 ± 0.039 | 0.926 ± 0.020 | 0.899 ± 0.024 |
| | Cross-attention | 0.632 ± 0.059 | 0.479 ± 0.048 | 0.845 ± 0.041 | 0.924 ± 0.022 | 0.901 ± 0.020 |
| | Interaction-aware (MSE) | 0.715 ± 0.017 | 0.549 ± 0.019 | 0.804 ± 0.029 | 0.903 ± 0.015 | 0.869 ± 0.024 |
| | Interaction-aware (Huber) | 0.729 ± 0.015 | 0.551 ± 0.015 | 0.796 ± 0.026 | 0.895 ± 0.016 | 0.853 ± 0.037 |
| 3MK8 | Ligand-only | 0.601 ± 0.047 | 0.454 ± 0.045 | 0.860 ± 0.037 | 0.930 ± 0.019 | 0.906 ± 0.024 |
| | Ligand + protein | 0.636 ± 0.043 | 0.477 ± 0.032 | 0.844 ± 0.031 | 0.926 ± 0.015 | 0.904 ± 0.016 |
| | Cross-attention | 0.618 ± 0.068 | 0.463 ± 0.049 | 0.850 ± 0.049 | 0.928 ± 0.025 | 0.908 ± 0.031 |
| | Interaction-aware (MSE) | 0.691 ± 0.084 | 0.530 ± 0.060 | 0.812 ± 0.068 | 0.906 ± 0.032 | 0.877 ± 0.039 |
| | Interaction-aware (Huber) | 0.666 ± 0.057 | 0.517 ± 0.049 | 0.827 ± 0.048 | 0.918 ± 0.021 | 0.894 ± 0.028 |
| 6QYO | Ligand-only | 0.629 ± 0.034 | 0.463 ± 0.039 | 0.851 ± 0.019 | 0.928 ± 0.011 | 0.907 ± 0.017 |
| | Ligand + protein | 0.664 ± 0.075 | 0.491 ± 0.050 | 0.833 ± 0.040 | 0.920 ± 0.021 | 0.902 ± 0.017 |
| | Cross-attention | 0.647 ± 0.051 | 0.473 ± 0.050 | 0.840 ± 0.038 | 0.921 ± 0.018 | 0.899 ± 0.018 |
| | Interaction-aware (MSE) | 0.703 ± 0.082 | 0.524 ± 0.052 | 0.812 ± 0.044 | 0.908 ± 0.021 | 0.886 ± 0.026 |
| | Interaction-aware (Huber) | 0.687 ± 0.055 | 0.501 ± 0.037 | 0.820 ± 0.047 | 0.912 ± 0.021 | 0.889 ± 0.029 |
| 5LOF | Ligand-only | 0.617 ± 0.033 | 0.461 ± 0.027 | 0.857 ± 0.019 | 0.933 ± 0.007 | 0.912 ± 0.012 |
| | Ligand + protein | 0.651 ± 0.046 | 0.481 ± 0.036 | 0.838 ± 0.040 | 0.923 ± 0.018 | 0.901 ± 0.020 |
| | Cross-attention | 0.654 ± 0.079 | 0.489 ± 0.069 | 0.837 ± 0.040 | 0.924 ± 0.015 | 0.904 ± 0.016 |
| | Interaction-aware (MSE) | 0.684 ± 0.078 | 0.499 ± 0.046 | 0.823 ± 0.036 | 0.911 ± 0.019 | 0.886 ± 0.023 |

| | | | | | | |
|---|---|---|---|---|---|---|
| | Interaction-aware (Huber) | 0.710 ± 0.073 | 0.524 ± 0.045 | 0.810 ± 0.036 | 0.905 ± 0.020 | 0.881 ± 0.019 |
| 4HW2 | Ligand-only | 0.588 ± 0.048 | 0.451 ± 0.043 | 0.865 ± 0.039 | 0.933 ± 0.021 | 0.914 ± 0.025 |
| | Ligand + protein | 0.616 ± 0.056 | 0.473 ± 0.057 | 0.853 ± 0.039 | 0.929 ± 0.020 | 0.902 ± 0.026 |
| | Cross-attention | 0.617 ± 0.054 | 0.461 ± 0.032 | 0.852 ± 0.041 | 0.926 ± 0.021 | 0.902 ± 0.028 |
| | Interaction-aware (MSE) | 0.660 ± 0.038 | 0.499 ± 0.032 | 0.831 ± 0.033 | 0.915 ± 0.017 | 0.889 ± 0.027 |
| | Interaction-aware (Huber) | 0.625 ± 0.041 | 0.477 ± 0.026 | 0.849 ± 0.033 | 0.922 ± 0.018 | 0.896 ± 0.024 |

*Mean bias is not tabulated for all models; the seed-42 ligand-only residual mean is in Table 3 of the main text.*

**Table S4. Y-scrambling control (interaction-aware model, MSE loss; training labels permuted within the training set; validation and test labels not permuted)**

| PDB | RMSE | MAE | $R^2$ | Pearson r | Spearman ρ |
|---|---|---|---|---|---|
| 5FDR | 1.646 ± 0.111 | 1.407 ± 0.114 | -0.031 ± 0.062 | -0.000 ± 0.413 | -0.028 ± 0.412 |
| 3MK8 | 1.647 ± 0.113 | 1.408 ± 0.117 | -0.032 ± 0.063 | 0.015 ± 0.363 | 0.024 ± 0.365 |
| 6QYO | 1.641 ± 0.115 | 1.430 ± 0.128 | -0.006 ± 0.008 | 0.071 ± 0.321 | 0.117 ± 0.339 |
| 5LOF | 1.641 ± 0.115 | 1.429 ± 0.129 | -0.006 ± 0.009 | 0.011 ± 0.451 | -0.007 ± 0.455 |
| 4HW2 | 1.644 ± 0.108 | 1.407 ± 0.108 | -0.028 ± 0.057 | -0.120 ± 0.409 | -0.086 ± 0.432 |

**Table S5. Per-seed internal test RMSE: ligand-only versus interaction-aware (MSE)**

| PDB | Seed | Ligand-only (LO) | Interaction-aware (IA) | Difference (IA − LO) |
|---|---|---|---|---|
| 5FDR | 42 | 0.677 | 0.727 | +0.050 |
| | 52 | 0.626 | 0.704 | +0.078 |
| | 62 | 0.531 | 0.693 | +0.163 |
| | 72 | 0.790 | 0.734 | -0.056 |
| | 82 | 0.571 | 0.716 | +0.145 |
| 5FDR | Summary | mean 0.639 | mean 0.715 | interaction-aware worse in 4/5; exact two-sided Wilcoxon p = 0.1875 |
| 3MK8 | 42 | 0.674 | 0.815 | +0.141 |
| | 52 | 0.600 | 0.661 | +0.061 |
| | 62 | 0.548 | 0.621 | +0.074 |
| | 72 | 0.577 | 0.620 | +0.043 |
| | 82 | 0.605 | 0.737 | +0.133 |
| 3MK8 | Summary | mean 0.601 | mean 0.691 | interaction-aware worse in 5/5; exact two-sided Wilcoxon p = 0.0625 |
| 6QYO | 42 | 0.586 | 0.711 | +0.125 |
| | 52 | 0.666 | 0.617 | -0.048 |

| | | | | |
|---|---|---|---|---|
| | 62 | 0.605 | 0.641 | +0.036 |
| | 72 | 0.660 | 0.827 | +0.167 |
| | 82 | 0.627 | 0.719 | +0.092 |
| 6QYO | Summary | mean 0.629 | mean 0.703 | interaction-aware worse in 4/5; exact two-sided Wilcoxon p = 0.1875 |
| 5LOF | 42 | 0.601 | 0.633 | +0.033 |
| | 52 | 0.607 | 0.705 | +0.098 |
| | 62 | 0.612 | 0.597 | -0.015 |
| | 72 | 0.674 | 0.801 | +0.127 |
| | 82 | 0.589 | 0.684 | +0.094 |
| 5LOF | Summary | mean 0.617 | mean 0.684 | interaction-aware worse in 4/5; exact two-sided Wilcoxon p = 0.1250 |
| 4HW2 | 42 | 0.667 | 0.673 | +0.005 |
| | 52 | 0.555 | 0.602 | +0.047 |
| | 62 | 0.560 | 0.686 | +0.126 |
| | 72 | 0.600 | 0.644 | +0.045 |
| | 82 | 0.556 | 0.697 | +0.141 |
| 4HW2 | Summary | mean 0.588 | mean 0.660 | interaction-aware worse in 5/5; exact two-sided Wilcoxon p = 0.0625 |

*With n = 5 pairs the smallest attainable two-sided exact Wilcoxon p-value is 0.0625; the tests are exploratory.*

**Table S6. Internal applicability domain: test-set MAE by maximum Tanimoto similarity to the training set (seed 42, ligand-only model, n = 162)**

| PDB | MAE (n), sim ≤0.3 | MAE (n), sim >0.3–0.4 | MAE (n), sim >0.4–0.5 | MAE (n), sim >0.5–0.6 | MAE (n), sim >0.6 | Residual mean | Residual SD | Spearman: max sim vs $\lvert$error$\rvert$ | Spearman: MC-dropout SD vs $\lvert$error$\rvert$ |
|---|---|---|---|---|---|---|---|---|---|
| 5FDR | 0.313 (2) | 0.577 (2) | 0.956 (4) | 0.866 (14) | 0.492 (140) | 0.128 | 0.665 | -0.344 | 0.337 |
| 3MK8 | 0.284 (2) | 0.843 (2) | 0.932 (4) | 0.865 (14) | 0.475 (140) | 0.138 | 0.659 | -0.291 | 0.186 |
| 6QYO | 1.125 (2) | 0.483 (1) | 0.213 (4) | 0.526 (20) | 0.390 (135) | 0.042 | 0.585 | -0.075 | 0.156 |
| 5LOF | 0.962 (2) | 0.513 (1) | 0.248 (4) | 0.636 (20) | 0.422 (135) | 0.221 | 0.559 | -0.222 | 0.148 |
| 4HW2 | 0.324 (2) | 0.494 (2) | 0.971 (4) | 0.863 (14) | 0.480 (140) | 0.130 | 0.655 | -0.303 | 0.303 |

*Morgan fingerprints, radius 2, 2,048 bits. Bins are right-closed. Residual = experimental − predicted. MC dropout: 20 stochastic passes with dropout active.*

**Table S7. External validation (BindingDB, n = 1,247): all ensemble metrics with 95% percentile bootstrap intervals (1,000 resamples, seed 42)**

| PDB | Model | RMSE | MAE | $R^2$ | Pearson r | Spearman ρ | Bias (pred − obs) |
|---|---|---|---|---|---|---|---|
| 5FDR | Ligand-only | 1.228 (1.181 to 1.278) | 0.956 (0.914 to 1.001) | 0.511 (0.478 to 0.545) | 0.737 (0.715 to 0.758) | 0.769 (0.744 to 0.792) | -0.276 (-0.342 to -0.212) |
| | Interaction-aware | 1.218 (1.170 to 1.265) | 0.957 (0.917 to 0.996) | 0.519 (0.483 to 0.554) | 0.749 (0.727 to 0.771) | 0.727 (0.698 to 0.754) | -0.357 (-0.422 to -0.294) |
| 3MK8 | Ligand-only | 1.241 (1.194 to 1.290) | 0.971 (0.929 to 1.015) | 0.501 (0.464 to 0.538) | 0.727 (0.704 to 0.750) | 0.756 (0.730 to 0.781) | -0.291 (-0.357 to -0.225) |
| | Interaction-aware | 1.213 (1.163 to 1.263) | 0.942 (0.900 to 0.982) | 0.523 (0.489 to 0.557) | 0.745 (0.723 to 0.767) | 0.738 (0.709 to 0.764) | -0.295 (-0.361 to -0.231) |
| 6QYO | Ligand-only | 1.257 (1.209 to 1.307) | 0.981 (0.935 to 1.025) | 0.488 (0.450 to 0.527) | 0.724 (0.699 to 0.747) | 0.734 (0.705 to 0.760) | -0.332 (-0.399 to -0.265) |
| | Interaction-aware | 1.084 (1.043 to 1.129) | 0.862 (0.825 to 0.898) | 0.619 (0.589 to 0.647) | 0.791 (0.772 to 0.809) | 0.782 (0.759 to 0.803) | -0.133 (-0.190 to -0.076) |
| 5LOF | Ligand-only | 1.211 (1.164 to 1.259) | 0.950 (0.908 to 0.991) | 0.524 (0.493 to 0.558) | 0.737 (0.716 to 0.759) | 0.766 (0.741 to 0.790) | -0.218 (-0.284 to -0.155) |
| | Interaction-aware | 1.019 (0.974 to 1.062) | 0.803 (0.767 to 0.837) | 0.663 (0.638 to 0.690) | 0.821 (0.804 to 0.838) | 0.813 (0.791 to 0.831) | -0.062 (-0.119 to -0.009) |
| 4HW2 | Ligand-only | 1.347 (1.297 to 1.402) | 1.036 (0.989 to 1.083) | 0.412 (0.367 to 0.456) | 0.702 (0.677 to 0.725) | 0.715 (0.685 to 0.743) | -0.496 (-0.566 to -0.426) |
| | Interaction-aware | 1.116 (1.072 to 1.162) | 0.881 (0.841 to 0.919) | 0.596 (0.566 to 0.626) | 0.782 (0.762 to 0.802) | 0.781 (0.758 to 0.802) | -0.208 (-0.269 to -0.151) |

*Interaction-aware minus ligand-only ΔRMSE (95% CI): 5FDR -0.010 (-0.035 to +0.016); 3MK8 -0.028 (-0.052 to -0.004); 6QYO -0.172 (-0.198 to -0.145); 5LOF -0.192 (-0.220 to -0.165); 4HW2 -0.231 (-0.264 to -0.199).*

**Table S8. External RMSE of the five individual seed models and of the five-seed ensemble**

| PDB | Seed | Ligand-only | Interaction-aware |
|---|---|---|---|
| 5FDR | 42 | 1.457 | 1.312 |
| | 52 | 1.460 | 1.199 |
| | 62 | 1.138 | 1.207 |
| | 72 | 1.065 | 1.328 |
| | 82 | 1.411 | 1.311 |

| | | | |
|---|---|---|---|
| | Seed mean ± SD | 1.306 ± 0.189 | 1.271 ± 0.063 |
| | Ensemble | 1.228 | 1.218 |
| | Paired (5 seeds) | | IA lower in 3/5; mean diff -0.0347; Wilcoxon p = 0.8125 |
| 3MK8 | 42 | 1.170 | 1.185 |
| | 52 | 1.526 | 1.376 |
| | 62 | 1.293 | 1.206 |
| | 72 | 1.127 | 1.223 |
| | 82 | 1.399 | 1.361 |
| | Seed mean ± SD | 1.303 ± 0.164 | 1.270 ± 0.091 |
| | Ensemble | 1.241 | 1.213 |
| | Paired (5 seeds) | | IA lower in 3/5; mean diff -0.033; Wilcoxon p = 0.625 |
| 6QYO | 42 | 1.105 | 1.013 |
| | 52 | 1.379 | 1.266 |
| | 62 | 1.221 | 1.114 |
| | 72 | 1.228 | 1.249 |
| | 82 | 1.501 | 1.103 |
| | Seed mean ± SD | 1.287 ± 0.154 | 1.149 ± 0.107 |
| | Ensemble | 1.257 | 1.084 |
| | Paired (5 seeds) | | IA lower in 4/5; mean diff -0.1377; Wilcoxon p = 0.125 |
| 5LOF | 42 | 1.269 | 1.048 |
| | 52 | 1.308 | 1.015 |
| | 62 | 1.135 | 1.008 |
| | 72 | 1.038 | 1.187 |
| | 82 | 1.543 | 1.188 |
| | Seed mean ± SD | 1.258 ± 0.192 | 1.089 ± 0.091 |
| | Ensemble | 1.211 | 1.019 |
| | Paired (5 seeds) | | IA lower in 4/5; mean diff -0.1695; Wilcoxon p = 0.1875 |
| 4HW2 | 42 | 1.315 | 1.335 |
| | 52 | 1.537 | 1.291 |
| | 62 | 1.063 | 1.001 |
| | 72 | 1.389 | 1.323 |
| | 82 | 1.650 | 1.072 |
| | Seed mean ± SD | 1.391 ± 0.225 | 1.204 ± 0.156 |
| | Ensemble | 1.347 | 1.116 |
| | Paired (5 seeds) | | IA lower in 4/5; mean diff -0.1866; Wilcoxon p = 0.125 |

*Ensemble RMSE is lower than the mean single-seed RMSE for every model (by 0.030–0.088). Exact two-sided Wilcoxon, $n = 5$ pairs; minimum attainable $p = 0.0625$.*

**Table S9. External RMSE by maximum Tanimoto similarity to the 1,617 curated ChEMBL compounds (ligand-only → interaction-aware)**

| PDB | ≤0.3 (n = 856) | >0.3–0.4 (n = 47) | >0.4–0.5 (n = 19) | >0.5–0.6 (n = 24) | >0.6 (n = 301) |
| --- | --- | --- | --- | --- | --- |
| 5FDR | 1.377 → 1.349 | 0.856 → 0.898 | 1.143 → 1.011 | 1.060 → 1.271 | 0.751 → 0.806 |
| 3MK8 | 1.382 → 1.356 | 0.977 → 0.789 | 1.292 → 0.853 | 1.084 → 1.235 | 0.776 → 0.779 |
| 6QYO | 1.403 → 1.177 | 0.965 → 0.790 | 1.301 → 1.062 | 1.076 → 1.138 | 0.773 → 0.811 |
| 5LOF | 1.346 → 1.100 | 0.891 → 0.796 | 1.292 → 1.027 | 1.116 → 1.154 | 0.774 → 0.765 |
| 4HW2 | 1.533 → 1.193 | 0.917 → 1.084 | 1.060 → 1.724 | 1.069 → 1.203 | 0.734 → 0.793 |

*Similarity is to the full curated ChEMBL set (a superset of any single training split), so it is a conservative estimate of similarity to each training set. Bins with n = 19–47 are imprecise.*

**Table S10. Provenance of the models used for external validation and agreement with Table 2 internal results**

| PDB | Source of the 10 models (5 seeds × 2 architectures) | Ligand-only internal RMSE | Interaction-aware internal RMSE |
| --- | --- | --- | --- |
| 5FDR | 3/10 previously saved checkpoint; 7/10 retrained in the external-validation notebook | 0.579 ± 0.048 (Table 2: 0.639; Δ -0.06) | 0.675 ± 0.059 (Table 2: 0.715; Δ -0.04) |
| 3MK8 | 10/10 previously saved checkpoint | 0.638 ± 0.078 (Table 2: 0.601; Δ 0.037) | 0.661 ± 0.058 (Table 2: 0.691; Δ -0.030) |
| 6QYO | 10/10 retrained in the external-validation notebook | 0.641 ± 0.041 (Table 2: 0.629; Δ 0.012) | 0.661 ± 0.055 (Table 2: 0.703; Δ -0.042) |
| 5LOF | 10/10 main-study model | 0.617 ± 0.033 (Table 2: 0.617; Δ -0.0) | 0.684 ± 0.078 (Table 2: 0.684; Δ 0.0) |
| 4HW2 | 10/10 previously saved checkpoint | 0.615 ± 0.059 (Table 2: 0.588; Δ 0.027) | 0.645 ± 0.033 (Table 2: 0.660; Δ -0.015) |

*The external-validation models do not reproduce Table 2 exactly for 5FDR, 3MK8, 6QYO and 4HW2 (differences up to 0.06); 5LOF reproduces it exactly. Retrained models used RDKit 2026.9.2 and saved checkpoints were trained under RDKit 2026.3.6.*

**Table S11. Model, training and software details**

| Item | Setting |
| --- | --- |
| Ligand graph | 19 atom features, 6 bond features; hydrogens as atom features, not nodes |
| Protein graph | Cα residue graph, 27 node features (20 one-hot + 6 z-scored properties + z-scored Cα B-factor), 4 edge features (distance, Δx, Δy, Δz; /10 Å), undirected edges at ≤10.0 Å |
| Encoder (all models) | Linear input projection to 128; 3 GINE layers (MLP 128-128, ReLU), LayerNorm, ReLU, dropout 0.1, residual connection; separate ligand and protein encoders |
| Ligand + protein | Mean-pooled protein embedding concatenated with pooled ligand features |
| Cross-attention | Multi-head attention, 4 heads, ligand atoms = queries, all residues = keys/values, attention dropout 0.1; output added to ligand embedding then LayerNorm; no spatial information |

| | |
|---|---|
| Interaction-aware | As cross-attention plus per-head bias from the atom–Cα distance: 16 Gaussian radial basis functions, centres evenly spaced 0–8 Å (spacing 0.53 Å), $\sigma = 0.5$ Å ($\gamma = 2.0$ Å$^{-2}$); bias MLP 16-16-4; residues > 8 Å masked ($-10^4$) |
| Readout | Masked mean and masked max over ligand atoms (padded batches via dense batching), concatenated; head 256-64-1, ReLU, dropout 0.1 |
| Pose generation | ETKDGv3 (up to 5 conformers, seed 42, random coordinates, 200 iterations), MMFF94 (RDKit default) minimisation, 500 iterations, in isolation (not in the pocket); MCS vs reference ligand: element match, bond order ignored, ring atoms to ring atoms only, 1 s limit; rigid alignment if ≥ 6 matched atoms (else centroid placement, flagged low confidence; none occurred); lowest-RMSD conformer kept; 40 s limit per ligand |
| Interaction edges | Ligand heavy atom → Cα within 8.0 Å (distance/8.0 as edge feature); ligand–ligand edges are covalent bonds; protein–protein edges are the ≤10 Å contact graph |
| Optimisation | AdamW, learning rate $1\times10^{-3}$, weight decay $1\times10^{-5}$, batch 32, gradient clipping 5.0, MSE on train-standardised pKi (Huber $\delta = 1$ pKi) |
| Schedule / stopping | ReduceLROnPlateau on validation RMSE (factor 0.5, patience 8); early stopping after 25 epochs without validation-RMSE improvement; maximum 150 epochs; 25 min safety limit; best-validation weights restored. Test set evaluated once, after model selection |
| Software | Python 3.13; RDKit 2026.3.6 (3MK8, 4HW2, 5LOF ChEMBL notebooks), 2026.9.1 (6QYO ChEMBL), 2026.9.2 (5FDR ChEMBL and all external-validation notebooks); Biopython 1.88; PyTorch Geometric 2.8.0.post1; NumPy 2.4.6; Google Colab GPU runtime, cuDNN deterministic |

### SUPPLEMENTARY FIGURES

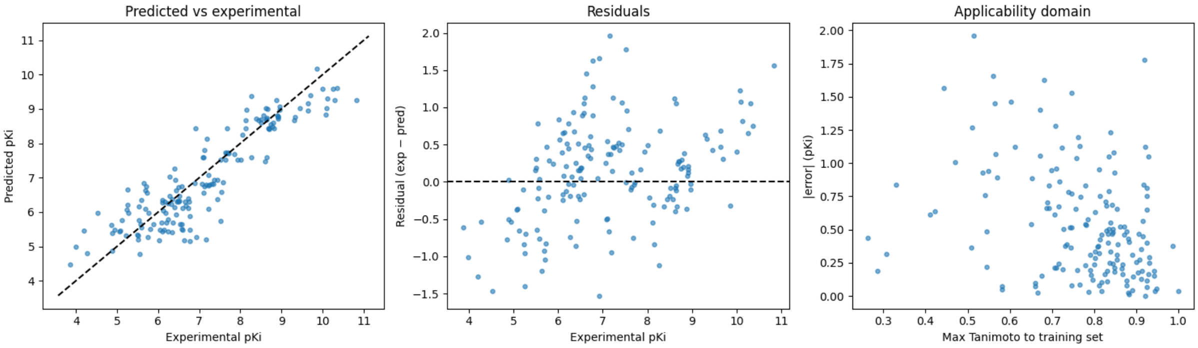


**Figure S1**. Evaluation of the ligand-only model for 5FDR on the scaffold-split test set (seed 42, n = 162). Left: predicted versus experimental pKi (dashed line, $y = x$). Middle: residuals (experimental − predicted) versus experimental pKi (mean residual 0.128, SD 0.665). Right: absolute error versus maximum Tanimoto similarity (Morgan, radius 2, 2,048 bits) to the training set (Spearman $\rho$ = -0.344).

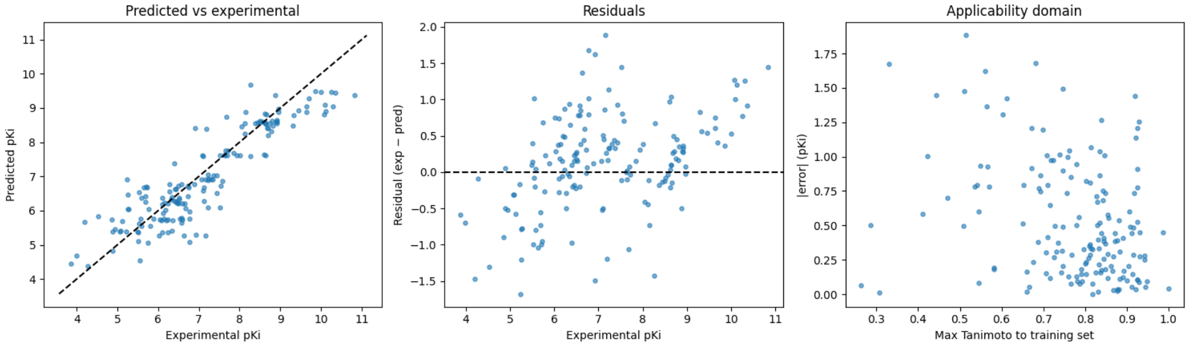


**Figure S2**. Evaluation of the ligand-only model for 3MK8 on the scaffold-split test set (seed 42, n = 162). Left: predicted versus experimental pKi (dashed line, $y = x$). Middle: residuals (experimental − predicted) versus experimental pKi (mean residual 0.138, SD 0.659). Right: absolute error versus maximum Tanimoto similarity (Morgan, radius 2, 2,048 bits) to the training set (Spearman $\rho$ = -0.291).

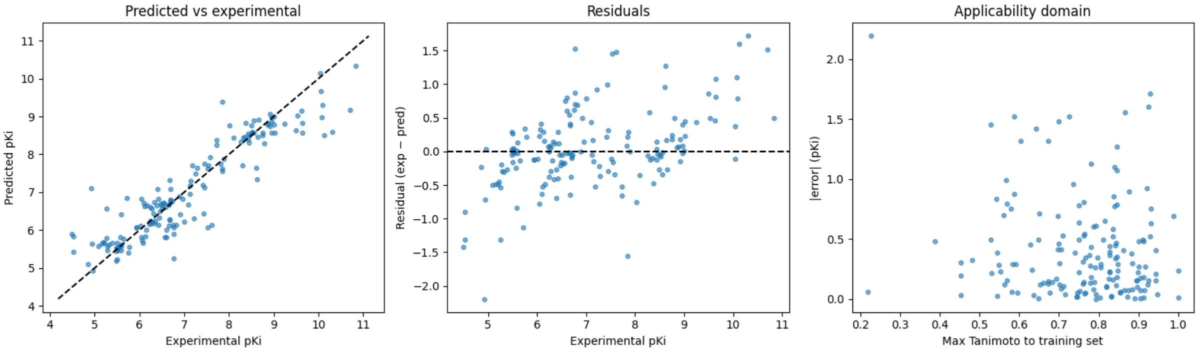


**Figure S3**. Evaluation of the ligand-only model for 6QYO on the scaffold-split test set (seed 42, n = 162). Left: predicted versus experimental pKi (dashed line, $y = x$). Middle: residuals (experimental − predicted) versus experimental pKi (mean residual 0.042, SD 0.585). Right: absolute error versus maximum Tanimoto similarity (Morgan, radius 2, 2,048 bits) to the training set (Spearman $\rho$ = -0.075).

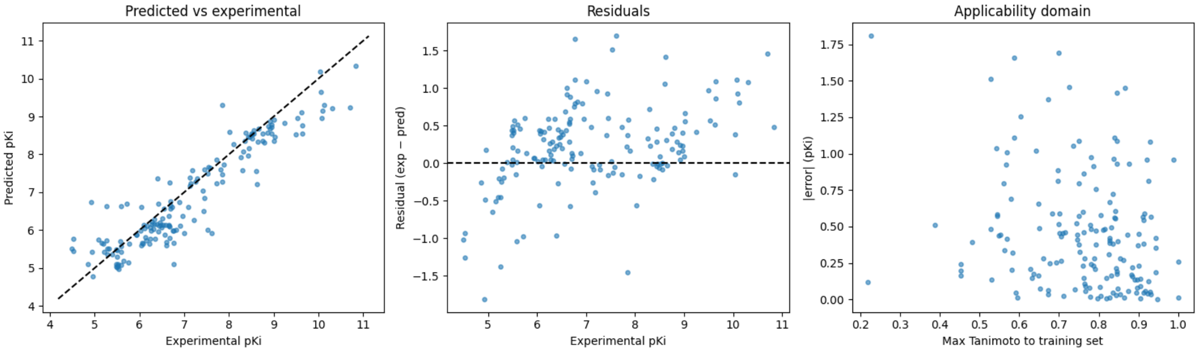


**Figure S4**. Evaluation of the ligand-only model for 5LOF on the scaffold-split test set (seed 42, n = 162). Left: predicted versus experimental pKi (dashed line, $y = x$). Middle: residuals (experimental − predicted) versus experimental pKi (mean residual 0.221, SD 0.559). Right: absolute error versus maximum Tanimoto similarity (Morgan, radius 2, 2,048 bits) to the training set (Spearman $\rho$ = -0.222).

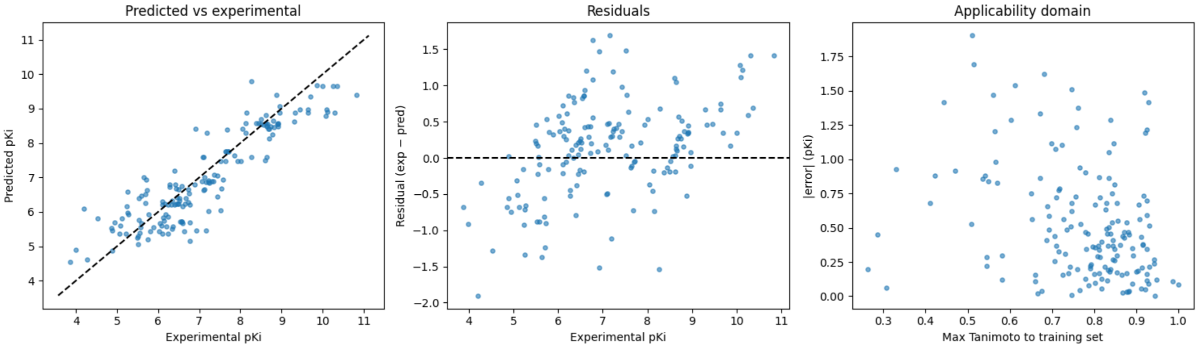


**Figure S5.** Evaluation of the ligand-only model for 4HW2 on the scaffold-split test set (seed 42, $n = 162$). Left: predicted versus experimental pKi (dashed line, $y = x$). Middle: residuals (experimental − predicted) versus experimental pKi (mean residual 0.130, SD 0.655). Right: absolute error versus maximum Tanimoto similarity (Morgan, radius 2, 2,048 bits) to the training set (Spearman $\rho = -0.303$).
